# Behavioral states are associated with microRNA-driven phenotypic canalization

**DOI:** 10.64898/2026.12.09.770657

**Authors:** Preston W. Simpson, Amy Kwan, Eirik Søvik, Jacob G. Holland, Lulu Lai, Nicole Leitner, Guy Bloch, Yehuda Ben-Shahar

## Abstract

Phenotypic canalization, post-developmentally, defines the organismal capacity to maintain specific phenotypic values irrespective of genetic noise and environmental fluctuation. In animals, phenotypic canalization is hypothesized to underlie the maintenance of behavioral states, or the probability an individual will exhibit stereotypic behavioral responses to environmental stimuli. Behavioral states maintain fitness via the regulation of species-specific behaviors associated with feeding, reproduction, and viability. However, the neurogenetic mechanisms underlying phenotypic canalization in the context of behavioral states remain mostly unknown. Due to their role as phenotypic buffering factors, we tested the hypothesis that some microRNAs (miRNAs) function as post-transcriptional regulators of the neurogenetic networks defining behavioral states. We used a comparative approach to identify transcriptomic shifts in miRNAs associated with nonreproductive division of labor in eusocial bee colonies and female mating status in the solitary vinegar fly *Drosophila melanogaster*. Through integrative genomic and genetic approaches, we identified *mir-210* as a conserved factor regulating the transition from nursing to foraging behaviors in *Apis mellifera*, as well as the behavioral states associated with virgin and post-mating reproductive status in *Drosophila* females. Although the specific molecular targets and neural substrates mediating the regulation of female behavioral states by *mir-210* remain unknown, our data indicate these effects are likely related to visual and/or olfactory stimulus response. We demonstrate some conserved, neuronally expressed miRNAs represent nodes in neurogenetic networks that maintain behavioral states associated with female reproductive states in insects, and provide insights into behavioral phenotypic canalization at the molecular and cellular levels.

## 1 Introduction

“Behavioral states” are internal neurophysiological states which define the probability an individual animal will exhibit a distinct suite of context-specific stereotypic behaviors in response to relevant stimuli (Flavell et al. 2022). Common examples of behavioral states include the modulation of sensory arousal thresholds during the sleep-wake cycle, alterations in sexual receptivity and selectivity during courtship, and sensitization to olfactory cues during starvation-induced food-seeking (Root et al. 2011; Lee and Dan 2012; Anderson 2016; Jung et al. 2020). The phenotypes associated with specific behavioral states are driven by complex neurogenetic processes that influence how an organism processes and integrates sensory information from the environment (Flavell et al. 2020). To remain effective, the robustness of a behavioral state depends on the ability of the nervous system to maintain specific phenotypic values despite the molecular and biochemical noise generated by environmental fluctuations, and innate genetic variations across conspecifics, representing a clear example of a post-developmental phenotypic canalization (Proulx and Phillips 2005). However, although the conceptual framework for describing behavioral states is well-established, the underlying molecular mechanisms that drive post-developmental behavioral states and maintain their robustness remain mostly unknown (Marques et al. 2020; Minasandra et al. 2025).

One well-established example of behavioral states is associated with the age-dependent division of labor in colonies of the Western honey bee (*Apis mellifera*) and other advanced eusocial insect species. In honey bees, this temporal polyethism is typified by the age-dependent regulation of distinct behavioral states in nonreproductive female workers associated with specific roles within the colony (*e.g.*, nursing and foraging) (Seeley 1982; Huang and Robinson 1996; Page et al. 2006; Smith et al. 2008). In the honey bee, age-dependent neuroendocrine pathways influence the probability an individual worker will engage in specific tasks, with young workers more likely to undertake nest-based nursing behaviors, while older individuals are more likely to forage for resources outside the hive (Johnson 2010; Siegel et al. 2013; Smith et al. 2022).

In contrast to the highly differentiated behavioral states of *A. mellifera* workers, the buff-tailed bumblebee (*Bombus terrestris*) represents a more flexible model of task allocation in nonreproductive females. Task allocation in *B. terrestris* is primarily determined through body size, which is developmentally regulated at the larval stage, with larger workers more likely to undertake foraging activities and smaller workers more likely to tend to the brood care (Spaethe and Weidenmüller 2002; Yerushalmi et al. 2006; Chole et al. 2019; Holland et al. 2021). Additionally, task performance in bumble bees such as *B. terrestris* is far more plastic than in *A. mellifera*, allowing a higher degree of variation in the relative allocation of foraging *versus* nursing activities by individual workers based on changes in colony needs and demography (Free 1955; Goulson et al. 2002; Ge et al. 2023). For example, many individual bumble bee workers switch between foraging and brood care activities, even within the same day (Yerushalmi et al. 2006; Crall et al. 2018; Holland et al. 2021; Fisher et al. 2022). Despite differences in the degree of canalization, both species maintain distinct neurophysiological states associated with nursing or foraging. Recent transcriptomic studies provide credible support to a common gene toolkit driving phenotypic canalization across these divergent systems of social regulation (Favreau et al. 2023; Shpigler et al. 2026).

One potential set of candidates for conserved nodes in the genetic networks that regulate behavioral states are microRNAs (miRNAs). These small (18–23 nt), non-coding RNAs function as post-transcriptional regulatory elements for protein-coding genes and are known to facilitate canalization in the context of developmental pathways (Bartel 2009; Gebert and MacRae 2019; Shang et al. 2023). Emerging data indicate that miRNAs provide pleiotropic buffering capacity, acting to limit noise inherent to gene activity (Gurtan and Sharp 2013; Jovelin 2013; Dai et al. 2024). Consequently, just as miRNAs ensure stable developmental outcomes, their buffering capacity makes them ideal candidates for the post-developmental canalization of behavioral states (Siciliano et al. 2013). Therefore, we hypothesized that some neuronally-enriched miRNAs are important phenotypic canalizing factors in the gene networks that drive behavioral states.

We tested our hypothesis by using a two-step comparative approach. In step one, we used brain transcriptomics in combination with manipulations of hive demography to identify brain-enriched miRNA associated with nursing vs. foraging behavioral states in two social bee species, *A. mellifera* and *B. terrestris*. By comparing small RNA transcriptomes from nurse and forager brains across species with distinct division-of-labor mechanisms, we identified the highly conserved *mir-210* as a candidate node in the gene networks regulating nursing vs. foraging related behavioral states. Notably, *mir-210* showed a strong association with foraging-related behaviors across both social frameworks. In step two, we established a potential causation between *mir-210* action and behavioral phenotypic canalization by testing the hypothesis that it plays a conserved role in regulating behavioral states associated with female reproductive status by using *Drosophila melanogaster* as a genetically tractable proof-of-principle model. Functioning as an evolutionarily distant, solitary ancestor, we hypothesized that the female post-mating response in *D. melanogaster*, characterized by a shift from sexual receptivity to oviposition, requires analogous canalization of state-specific sensory processing and integration. Supporting our hypothesis, we identified substantial enrichment of *mir-210* in *Drosophila* visual and olfactory tissues, along with behavioral data indicating a disruption of wild type oviposition behavior in *mir-210* null females. Our findings demonstrate a conserved function for *mir-210* in the post-developmental canalization of behavioral states across all three lineages, representing a promising common thread in the evolution of sociality in insects.

## 2 Materials and Methods

### 2.1 Bee sample collection and RNA extraction

Honey bee (*Apis mellifera*) workers were collected from both unmanipulated colonies with a typical age demography, and single-cohort colonies in which all the workers are of a similar age. To generate single-cohort colonies, honeycomb frames containing pupae were removed from a field colony and placed in a 33 °C, 95% relative humidity incubator. One-day-old emerging adults (n ≈ 1000) were collected over a 24-hour period from hives located at the Tyson Research Center in St. Louis, Missouri. Individual honey bees were then marked on the thorax with paint and introduced into a hive containing an unrelated queen. In the absence of older workers, same-aged bees assume both nursing and foraging roles, a phenomenon known as precocious foraging. To maintain the single-cohort design, frames with emerging bees were removed after the initial collection, preventing further recruitment and yielding over-aged nurses and normally aged foragers later in the colony cycle.

Bumble bee (*B. terrestris*) samples were sourced from commercial colonies founded by sister-queens (n = 24) provided by Pollination Services Yad-Mordechai, Kibbutz Yad-Mordechai, Israel. Nurses were identified by repeated brood care observations during in-nest behavioral scans, and foragers by repeated foraging observations. Specifically, we used only workers for which there were at least 5 records across nest and foraging scans (mean across selected individuals = 23 records). Secondly, workers with a nursing score ≥ 30%, and a foraging score ≤ 2 were classed as nurses (n = 83). The nursing score was the proportion of in-nest records that the individual was tending brood. Workers with a foraging score ≥ 5 were classed as foragers (n = 73). The foraging score was the sum of records leaving the nest and returning to the nest; records where the individual returned to the nest with pollen were weighted by 2, since these were the only cases where the individual had definitely been foraging. We confirmed that these nurses and foragers differed significantly in both nursing score (Wilcoxon rank sum test, W = 1711, n = 156, p < 0.001) and foraging score (Wilcoxon rank sum test, W = 0, p < 0.001) and their ranges did not overlap in the ratio of foraging score to nursing score. All *B. terrestris* sample data, including foraging scores and metadata for the samples used in this study are available in Table S1. To confirm that the assigned task associations reflected real differences, k-means clustering was used to divide individuals into 3 groups based on the associations between recorded behavior frequencies (Figure S1).

For *A. mellifera*, samples representing four pooled biological replicates of worker brains per colony paradigm and task association were flash-frozen in liquid nitrogen immediately upon collection; for *B. terrestris*, four individual worker brains per task association were flash-frozen similarly (Table S1). Whole brains were freeze-dried and dissected under RNase-free conditions, and total RNA, including small RNAs, was extracted using TRIzol (Thermo Fisher Scientific) and standard manufacturer’s protocol. RNA integrity was verified with an Agilent Bioanalyzer through the Washington University Genome Technologies Access Center, and only samples with RIN > 8 underwent additional processing.

### 2.2 Library preparation and sequencing

Small RNA libraries were prepared using the TruSeq Small RNA Library Preparation Kit (Illumina) by following standard protocols employed by the Genome Technology Access Center at Washington University. Indexed libraries were pooled in equimolar concentrations and sequenced on an Illumina HiSeq 2500 platform to generate single-end 50 bp reads.

### 2.3 Bioinformatic analysis

Basecalling and demultiplexing were performed using bcl2fastq v2.0 software (Illumina). Pre-miRNA (hairpin) expression was evaluated to more accurately reflect transcriptional activity than can be recovered from analysis of mature miRNAs alone (Lee et al. 2008). For *A. mellifera*, small RNA sequencing reads were aligned to *A. mellifera* precursor hairpins (and to mature miRNA sequences; Table S3) from miRBase v22 using Bowtie v1 and allowing one mismatch to generate read count tables (Langmead et al. 2009; Kozomara et al. 2019). Because miRBase v22 contains no native *B. terrestris* entries and the NCBI RefSeq *B. terrestris* annotation (iyBomTerr1.2, GCF_910591885.1) lacks annotated miRNAs, *B. terrestris* libraries were re-parsed natively onto iyBomTerr1.2 using a two-tier conserved hairpin mapping strategy. All 252 *A. mellifera* miRBase v22 hairpins were aligned directly to iyBomTerr1.2 with Rsubread v2.26.0 (Liao et al. 2019). Next, unresolved hairpins were anchored via their mature sequences using Rbowtie v1.52.0 (-v 2), requiring exact 7-nt seed identity, ≤2 total mismatches, and validated native stem-loop duplex pairing via pwalign v1.8.0 and Biostrings v2.80.1, yielding 141 non-overlapping native *B. terrestris* hairpin loci (Aboyoun and Gentleman 2026; Pagès et al. 2026). Raw *B. terrestris* reads were trimmed of 3′ Illumina TruSeq Small RNA adapters and terminal ambiguous bases (retaining 16–50 nt reads), aligned to iyBomTerr1.2 with Rbowtie and indexed with Rsamtools v2.28.0 (Morgan et al. 2026).

Read count tables were imported into R v4.6.0 (R Core Team 2025) and filtered to retain hairpins exceeding 0.5 counts per million (CPM) in at least two samples (193 expressed features in *A. mellifera*; 107 in *B. terrestris*). Differential expression analysis between foragers and nurses was conducted using DESeq2 v1.52.0 under a negative binomial generalized linear model, with Benjamini–Hochberg adjustment for multiple testing (Love et al. 2014). For volcano plot visualization, miRNAs were categorized using a nominal significance threshold of p < 0.05 and fold-change threshold of |log2FC| ≥ 1.0 (distinguishing upregulated, downregulated, and p < 0.05 with |log2FC| < 1.0 miRNAs from non-significant miRNAs), with plots generated using ggplot2 v4.0.3, ggrepel v0.9.8, and patchwork v1.3.2 (Wickham 2016; Pedersen 2025; Slowikowski 2026). Principal component analysis (PCA) was performed on variance-stabilizing transformed (VST) normalized counts from DESeq2. For honey bee datasets, differential miRNA expression was evaluated across both traditional colonies and age-controlled single-cohort colonies (analyzed separately and pooled) to validate robustness. Multiple sequence alignment of mature *mir-210-3p* was generated using ClustalOmega (Sievers et al. 2011).

### 2.4 Fly husbandry and strains

All strains of *D. melanogaster* were reared on standard cornmeal-agar food at 25 °C under a 12:12 h light:dark cycle. Standard Canton-S *w+* (CS *w+*) strain was used as the wildtype control, and *mir-210* null flies were sourced from a GAL4 knock-in allele available at the Bloomington Drosophila Stock Center (BDSC #58899) and backcrossed into the Canton-S *w*+ background. Unless otherwise indicated, all focal experimental flies used for behavioral assays were females.

### 2.5 Behavioral assays

#### Fly husbandry and mating setup

Virgin wildtype and *mir-210^null^* females and wildtype males were collected within four hours of eclosion under light CO₂ anesthesia. Females and males were separated into groups of ten by sex and genotype and housed in standard *Drosophila* food vials. Additional virgin males were isolated individually for use in mating assays. After 24 hours, groups of 10 virgin females (wildtype or *mir-210^null^*) were combined with 10 wildtype virgin males in small vials (16.5 mm x 95 mm) with standard fly food to permit mating. Vials were labeled with the date and genotype of both sexes. Following 48 hours of cohabitation, males were discarded, and females retained for behavioral assays without anesthesia.

#### Behavioral arena preparation

Behavioral assays were conducted in 60 mm Petri dish arenas containing 7 mL of grape agar medium. Half of the arena lid was shaded with black electrical tape to obstruct the overhead light source, creating distinct shaded and unshaded halves. To promote oviposition, yeast paste (6g live yeast in 10 mL distilled water) was applied equally to both sides of the arena using a 5 mL syringe.

#### Oviposition assay

Groups of five mated females (wildtype or *mir-210^null^*) were aspirated into prepared arenas. Each group was tested under two variable environmental contexts: (1) females alone or (2) females with five additional wildtype males. Arenas were randomly assigned blind identifiers to ensure unbiased scoring. Flies were left in arenas for 24 hours, after which adults were removed and eggs were counted in both the shaded and illuminated halves. Each experimental paradigm was replicated a minimum of 15 times, yielding four treatment groups: 1) mated wildtype females without males; 2) mated wildtype females with wildtype males; 3) mated *mir-210^null^* females without males; 4) mated *mir-210^null^* females with wildtype males.

### 2.6 Statistical methods

All small RNA-seq analyses were conducted using R (v4.6.0) unless otherwise indicated. For both *A. mellifera* and *B. terrestris* small RNA-seq datasets, differential expression between foragers and nurses was tested using the DESeq2 Wald test with Benjamini–Hochberg false discovery rate (FDR) correction applied to account for multiple comparisons. Principal component analysis (PCA) was performed on variance-stabilizing transformed (VST) normalized counts to visualize variation among biological replicates. *Drosophila* behavioral assays were analyzed using 2 × 2 factorial generalized linear models (GLMs; Genotype × Male Presence). The dark preference index, calculated as the proportion of total eggs laid on the shaded half of the arena (Dark / [Dark + Light]), was modeled using a beta regression GLM after applying the Smithson and Verkuilen transformation into the open (0, 1) interval, and total 24-hour egg counts were modeled using a negative binomial GLM (Venables and Ripley 2002; Smithson and Verkuilen 2006; Cribari-Neto and Zeileis 2010). Post-hoc pairwise comparisons were conducted on estimated marginal means, with compact letter display groupings assigned at α = 0.05 (Lenth and Piaskowski 2026).

### 2.7 Quantitative RT-PCR analysis

Worker honey bees (*A. mellifera*) were sampled from managed hives in the St. Louis, Missouri metropolitan area and randomly assigned to four cohorts of n = 15 individuals. Central brains, optic lobes, antennae, and legs were immediately dissected in ice-cold PBS and stored at −80 °C. For *D. melanogaster*, Canton-S *w*+ flies were reared on standard cornmeal fly food medium under a 12:12 light/dark cycle at 25 °C. Virgin males and females were collected within 4 hours of eclosion under light CO2 anesthesia. Mated cohorts were established by co-housing 10 virgin females with 10 virgin males for 48 hours in standard vials with food, with virgin female individuals from the same cohort isolated in groups of 10 under the same conditions. Following the 48-hour mating period, females were isolated in groups of n = 30 flies by mating status for 24 hours on fresh media before being flash-frozen in liquid nitrogen and vortexed for 15–30 seconds to cleanly isolate heads from body tissues.

For all samples, total RNA was isolated from homogenates using standard TRIzol reagent (ThermoFisher) and manufacturer’s protocol. Reverse transcription and quantitative PCR was conducted using a modified protocol for small RNAs from Varkonyi-Gasic and Hellens 2010. Quantitative PCR was carried out on a Bio-Rad CFX Opus 96 Real-Time PCR System using iTaq Universal SYBR Green Supermix (Bio-Rad) and target-specific forward primers (*mir-210-3p*: 5′-GAGCGGCTTGTGCGTGTG-3′; *mir-210-5p*: 5′-TAGCCAAGCTGCTGGCCA-3′) and a shared stem-loop reverse primer (5′-CCAGTGCAGGGTCCGAGGTA-3′). For an internal reference, the small nuclear RNA gene *U6* (forward: 5′-ACTTGCTTCGGCAGTACATATAC-3′, reverse: 5′-CGATTTTGCGTGTCATCCTTG-3′) was chosen. Relative quantification was performed using the comparative Cq (ΔΔCq) method (Livak and Schmittgen 2001). For *A. mellifera* tissue profiling, relative expression values were visualized as box-and-whisker plots on a logarithmic scale. For *D. melanogaster* virgin versus mated head comparisons, MIQE-compliant processing was implemented, excluding single technical outlier wells when triplicate range exceeded 0.50 Cq, auditing exponential-phase PCR efficiency via LinRegPCR, and excluding biological replicates that showed reference gene template saturation (>3 SD above the mean), producing n = 3 virgin versus n = 4 mated replicates for *mir-210-3p* and n = 3 versus n = 3, respectively for *mir-210-5p* (Ramakers et al. 2003; Bustin et al. 2009). Group differences in log2 fold change (−ΔΔCq) were tested using Welch’s two-sample unequal-variance t-test. Data analyses were performed using the readxl, dplyr, betareg, MASS, and emmeans packages, with all plots generated using ggplot2 (Wickham 2016).

## 3 Results

### 3.1 Comparative microRNAome profiles reflect divergent social architectures in *A. mellifera* and *B. terrestris*

Comparative analyses of the brain microRNAome in nurses and foragers from typical honey bee and bumblebee colonies revealed a complex landscape of conserved and species-specific expression patterns. Volcano plots of *A. mellifera* hairpin miRNAs identified a distinct set of miRNAs differentially expressed on a task-related basis, including a significant upregulation of *mir-210* in the brains of foragers relative to their nursing counterparts (Figure 1A; Table S5). Comprehensive lists of all identified hairpin and mature miRNAs from single-cohort *A. mellifera* colonies are available in Tables S2 and S3, respectively. Principal component analysis (PCA) of *A. mellifera* samples revealed further moderate task-specific clustering of captured hairpin miRNAs (Figure 1B). Mature strand analysis in single-cohort *A. mellifera* indicated a more nuanced shift in miRNA expression compared to the hairpin, with several miRNAs demonstrating reduced significance across task-related behaviors (Table S3). Similar PCA and gene-by-gene analysis in *B. terrestris* uncovered weaker task-associated clustering and fewer differentially expressed hairpin miRNAs segregating by behavioral state, although *mir-210* retained a statistically significant association with foraging-related state (Figure 1C, D; Table S6). The distinct miRNA profiles in both bee species may recapitulate their divergent social structure. While *A. mellifera* exhibits a highly canalized, age-related division of labor, *B. terrestris* displays a more flexible, size-related task repertoire, consistent with the comparatively weaker transcriptomic clustering of task-associated miRNAs.

**Figure 1.**
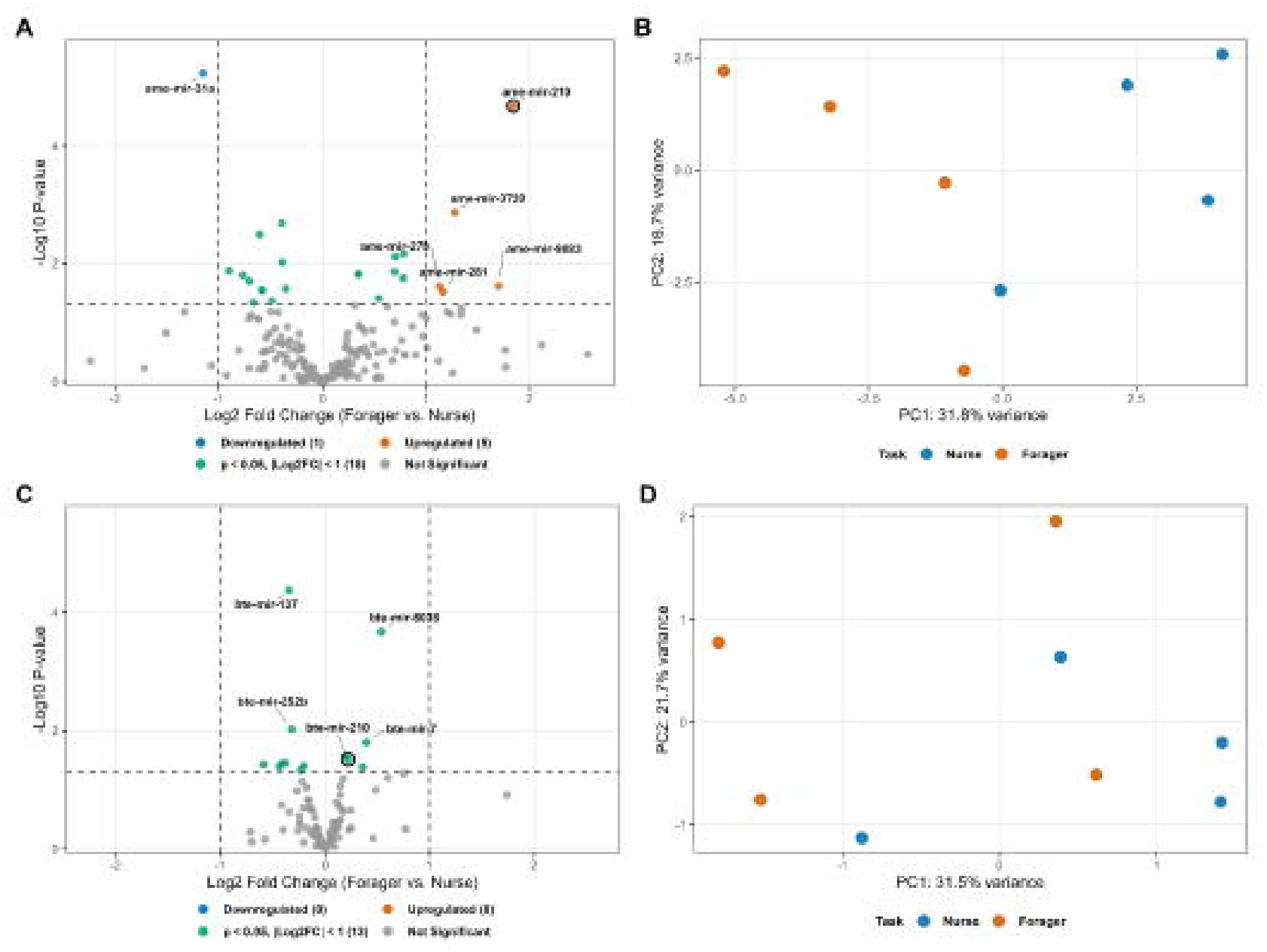
Task-specific miRNA expression profiles in *A. mellifera* and *B. terrestris* brains from typical colonies. (A) Volcano plot of differentially expressed hairpin miRNAs between *A. mellifera* foragers and nurses (traditional colonies; 189 of 193 globally expressed hairpins with non-zero counts in traditional colonies). (B) Principal component analysis (PCA) of miRNA counts from *A. mellifera* brains, showing moderate separation between nurse (blue) and forager (vermilion) samples. (C) Volcano plot of differentially expressed native hairpin miRNAs between *B. terrestris* foragers and nurses (n = 107 tested). (D) PCA of VST-normalized miRNA counts from *B. terrestris* brains, showing weak separation between nurse and forager samples. For volcano plots (A, C), differential expression was evaluated using DESeq2 (Forager vs. Nurse) with dashed lines denoting a nominal significance threshold of p < 0.05 (horizontal) and |log2 fold change| ≥ 1.0 (vertical). Colors distinguish upregulated (vermilion; p < 0.05, log2FC ≥ 1.0), downregulated (blue; p < 0.05, log2FC ≤ −1.0), significantly altered below the fold-change cutoff (blue-green; p < 0.05, |log2FC| < 1.0), and non-significant (grey; p ≥ 0.05) miRNAs; Benjamini–Hochberg adjusted p-values are reported in Tables S5–S6. For ease of identifiability, *mir-210* is circled in both volcano plots, and top differentially expressed miRNAs are labeled.

### 3.2 Single-cohort analysis decouples the influence of task performance and age on brain miRNA abundance in *A. mellifera*

Due to the temporal separation of *A. mellifera* worker demography, in which foragers tend to be older than nurses, observed changes in miRNA expression could be attributed to age, task, or both. To determine if observed differences in miRNA expression are attributable to behavioral state and not age-dependent processes, we conducted PCA analysis of hairpin miRNAs from single-cohort *A. mellifera* workers raised under controlled conditions (Figure 2). To limit the potentially confounding effect of age, single-cohort colonies were established using same-aged workers. In the absence of older workers, a subset of single-cohort workers will precociously transition to foraging, decoupling age from behavioral task. Principal Component 1, which accounted for 30% of the total variance, separated the samples primarily based on task. A secondary separation was evident along Principal Component 2, which segregated samples by age, with young and old individuals clustering separately. Our analysis indicates behavioral state is the primary factor explaining the variance in our dataset, followed closely by age. Together, our analyses support the hypothesis that differing behavioral states in the honey bee are associated with distinct shifts in microRNA regulation.

**Figure 2.**
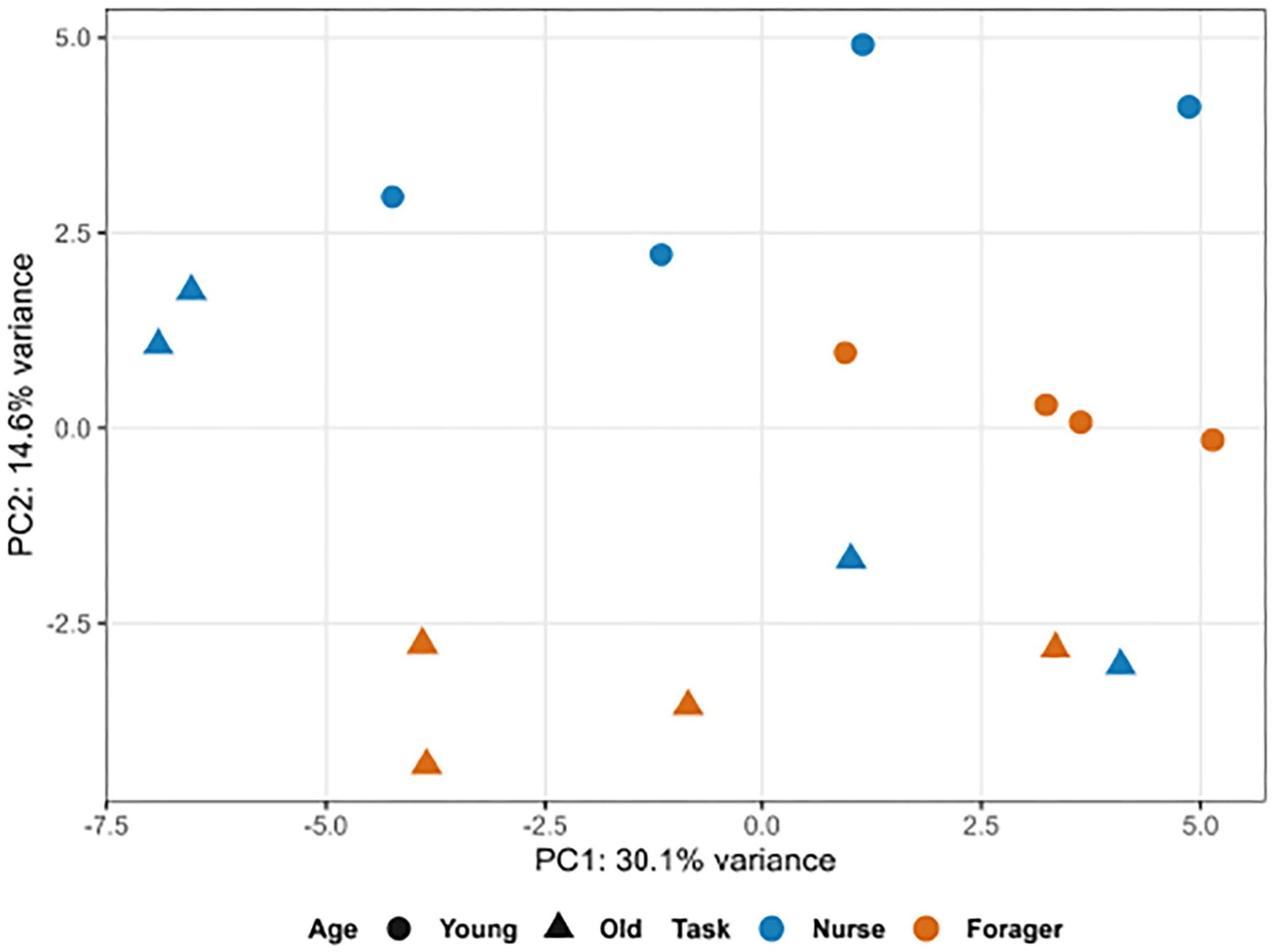
PCA of brain-expressed hairpin miRNAs from single-cohort *A. mellifera* workers. Colors denote task (blue, nurse; vermilion, forager) and shapes denote worker age (circle, young; triangle, old), illustrating primary separation by behavioral task along PC1 (30.1% variance) and secondary separation by age along PC2 (14.6% variance).

To map expression *of mir-210* in the honey bee brain, we examined relative expression of *mir-210-3p* and *mir-210-5p* arms independently in foragers. Both arms localize in key sensory processing tissues, including the central brain, optic lobes, and antennae (Figure 3). Enrichment in regions necessary for perceiving environmental cues relevant to task-related behaviors further supports a role for *mir-210* in modulating sensory input and behavioral state in our *A. mellifera* model.

**Figure 3.**
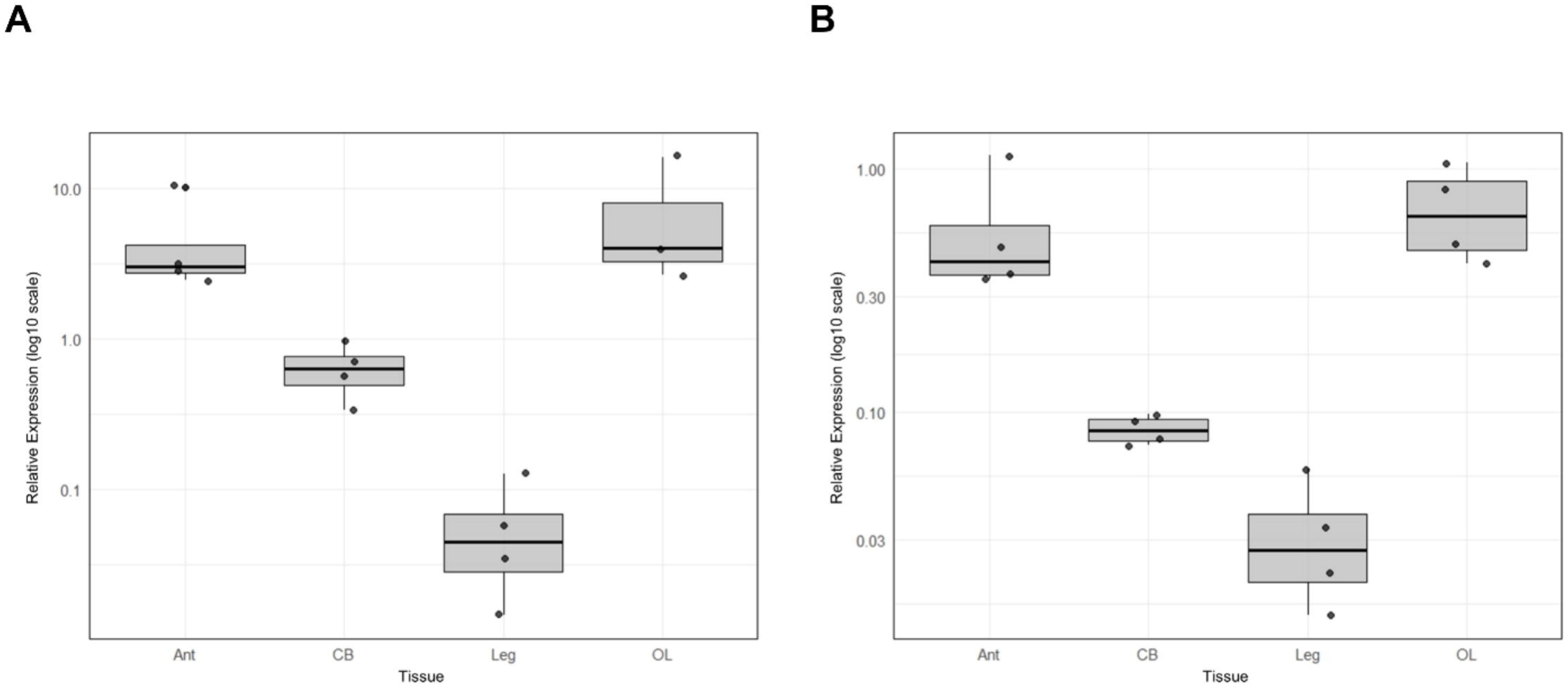
Relative expression of mature *mir-210* transcripts in sensory tissues of *A. mellifera* foragers. Relative expression of the (A) mature *mir-210-3p* and (B) mature *mir-210-5p* arms in antennae (Ant), central brain (CB), leg, and optic lobes (OL) of *A. mellifera* foragers, as determined by qRT-PCR. Each tissue was evaluated across four biological replicates (n = 4), with each replicate comprising pooled tissue from 15 individuals. Data are presented on a logarithmic scale.

### 3.3 Evolutionary conservation of the *mir-210* seed sequence in social and solitary insects

A prominent finding in our bee study was the state-dependent enrichment of *mir-210*, made further remarkable by its evolutionary history. Multiple sequence alignment of the mature *mir-210-3p* arm in humans (*Homo sapiens*), mice (*Mus musculus*), the vinegar fly (*D. melanogaster*), Western honey bees (*A. mellifera*), and the buff-tailed bumble bee (*B. terrestris*) revealed 100% conservation of the 7-nucleotide seed sequence (5′-UGUGCGU-3′) and 19 consecutive invariant bases across all five taxa, with complete sequence identity between *A. mellifera* and *B. terrestris* (22/22 nt) and across nucleotides 2–23 of *D. melanogaster* (Figure 4). Given this exceptional sequence conservation across the functional mature strand and critical seed region, we hypothesized strong evolutionary constraint and functional conservation of *mir-210* mRNA targets across these clades. As proposed by the Reproductive Ground Plan Hypothesis, the gene networks governing eusocial division of labor are derived from evolutionarily older pathways regulating female reproductive behavior in solitary insects (West-Eberhard 1987; Amdam et al. 2004; Søvik et al. 2015). To test this hypothesis, we leveraged the robust neurogenetic tools available in the solitary vinegar fly, *D. melanogaster*, by using the female post-mating response, a highly canalized behavioral shift triggered by copulation, as a homologous model for the non-reproductive behavioral states of *A. mellifera* workers.

**Figure 4.**
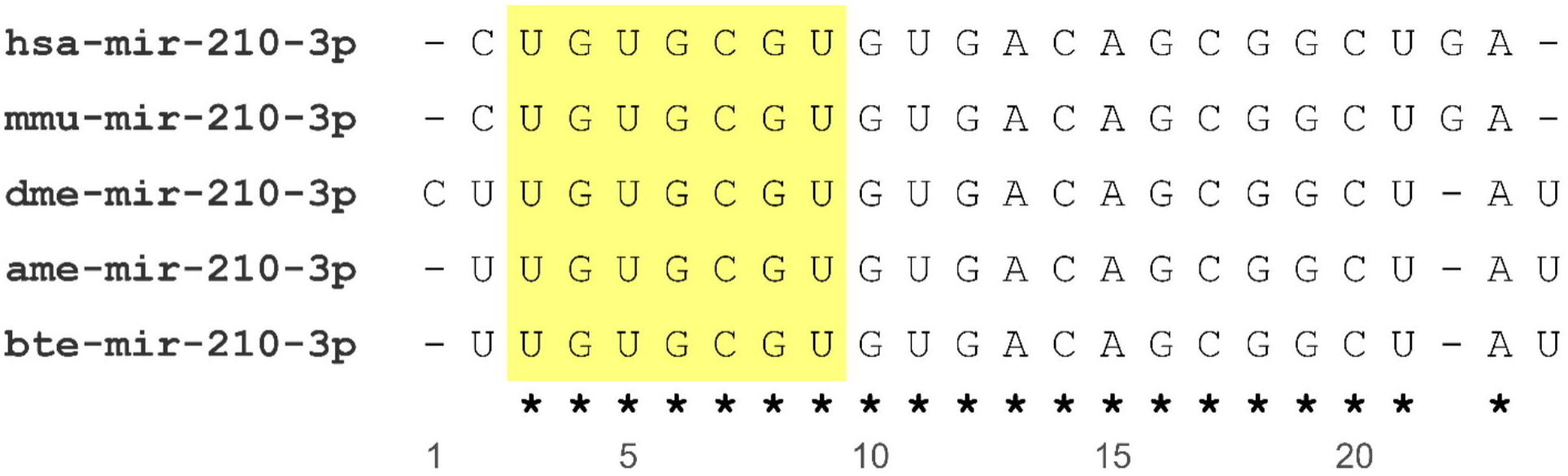
Sequence alignment and seed conservation of mature *mir-210-3p*. Multiple sequence alignment of the mature *mir-210-3p* sequence (5′ to 3′ orientation) across humans (*Homo sapiens*, MIMAT0000267), mice (*Mus musculus*, MIMAT0000658), the vinegar fly (*D. melanogaster*, MIMAT0000355), Western honey bees (*A. mellifera*, MIMAT0001477), and the buff-tailed bumble bee (*B. terrestris*, iyBomTerr1.2). The conserved 7-nucleotide seed sequence (5′-UGUGCGU-3′) is highlighted in yellow, indicating strong evolutionary constraint. Asterisks denote the 20/24 aligned columns exhibiting complete conservation across all five species.

### 3.4 *Mir-210* is enriched in the visual and olfactory system of *D. melanogaster* and demonstrates mating-specific expression

To first bolster our comparative approach, expression of *mir-210* in *D. melanogaster* was assessed using a *mir-210*-GAL4 knock-in driver crossed to a UAS-GFP reporter, with robust expression evident in the brain and sensory tissues, corroborating expression patterns in *A. mellifera* (Figure 5). Additionally, *in silico* analysis using FlyAtlas2 revealed strong expression of *mir-210* in the female head, thorax, and reproductive tract, consistent with its hypothesized role in both sensory and reproductive physiology (Table S4; Leader et al. 2018). To ensure further tractability of our cross-species model, we performed quantitative real-time PCR (qRT-PCR) on whole female heads in *D. melanogaster*, comparing virgin and mated individuals. Following MIQE quality control, mated females exhibited significant upregulation of the guide *mir-210-3p* strand compared to virgins (mean log2FC = +1.15, Welch’s t = 3.09, two-tailed p = 0.028; Figure 6A), alongside an upward trend for *mir-210-5p* (mean log2FC = +0.99, Welch’s t = 2.38, two-tailed p = 0.090; Figure 6B).

**Figure 5.**
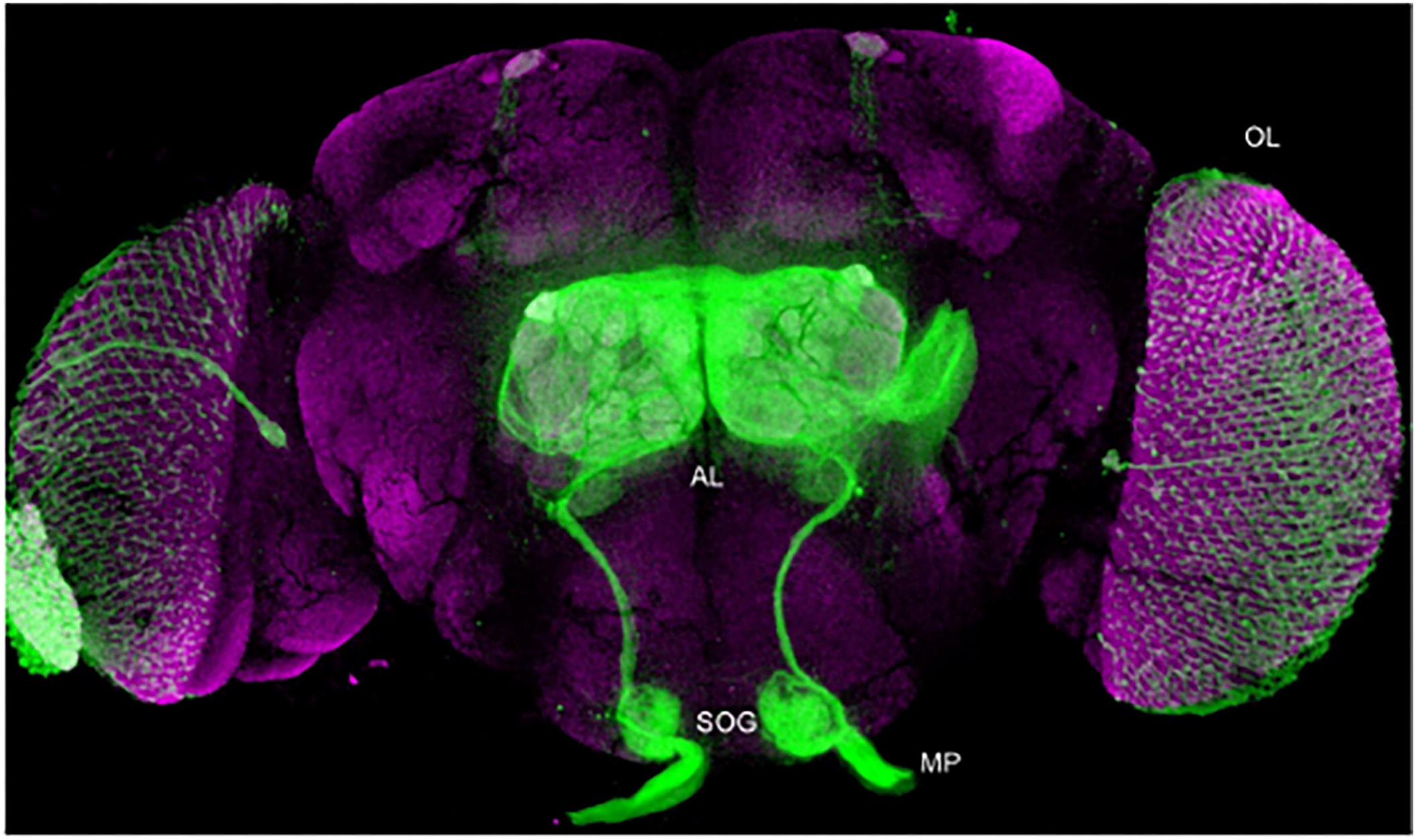
Expression pattern of *mir-210* in the *D. melanogaster* brain and sensory tissues. Visualization of *mir-210* expression using a *mir-210-GAL4* driver to express a *UAS-GFP* reporter (green) in adult female *D. melanogaster*. Robust expression is observed in the antennal lobes (AL), suboesophageal ganglion (SOG), maxillary palps (MP), and optic lobes (OL).

**Figure 6.**
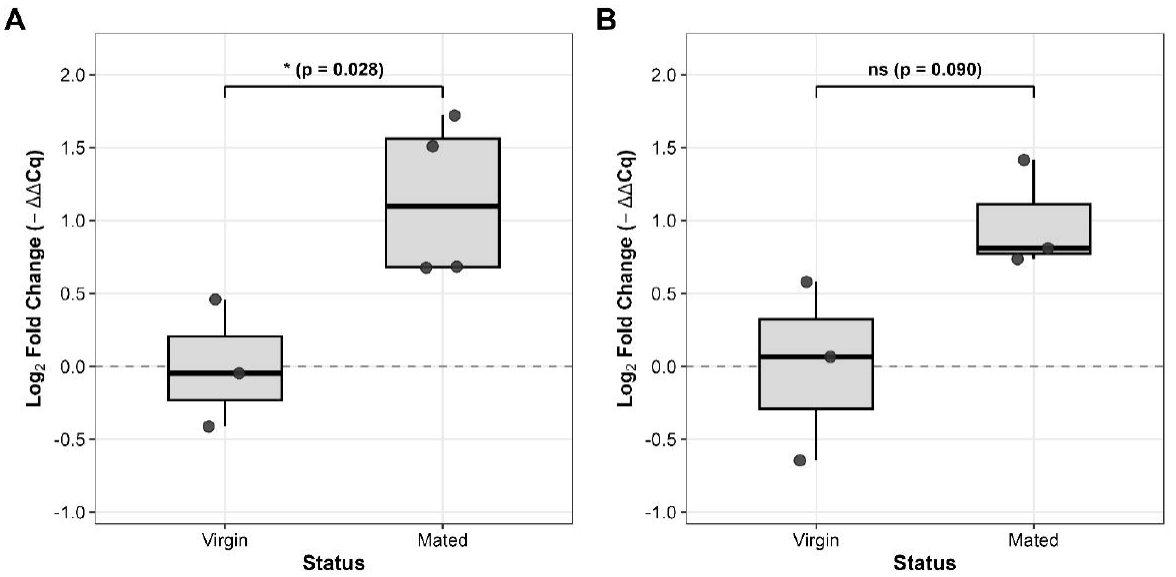
Post-mating upregulation of mature *mir-210* transcripts in whole heads of virgin and mated female *D. melanogaster*. Log2 fold change (−ΔΔCq, normalized to *U6* and calibrated to the QC-validated virgin baseline; dashed horizontal line at 0) is shown separately for the (A) mature *mir-210-3p* (n = 3 virgin, n = 4 mated) and (B) mature *mir-210-5p* (n = 3 virgin, n = 3 mated), with each biological replicate comprising pooled heads from 30 individuals. Mating status is indicated on the x-axis. Statistical comparisons were evaluated via two-tailed Welch’s unequal-variance t-tests (* p = 0.028 for *mir-210-3p*; ns, p = 0.090 for *mir-210-5p*).

### 3.5 Loss of *mir-210* disrupts post-mating behavioral states in *D. melanogaster*

To test the functional relevance of *mir-210* in female reproductive behavior, we performed oviposition light-avoidance and egg-laying assays using *mir-210* loss-of-function mutants (n = 15 arenas per group). *mir-210* null females displayed a significant reduction in oviposition in the shaded half of the arena (Dark Preference Index) compared to wildtype (CS w+) controls both without males and with males (Figure 7A), suggesting an impairment in visual processing. Additionally, while baseline fecundity without males was comparable between genotypes (p = 0.130), *mir-210* mutant females exhibited a severe reduction in total oviposition in the presence of males (Figure 7B), indicating a potential failure in the transition to a post-mating behavioral state and reversion to pre-mating priorities.

**Figure 7.**
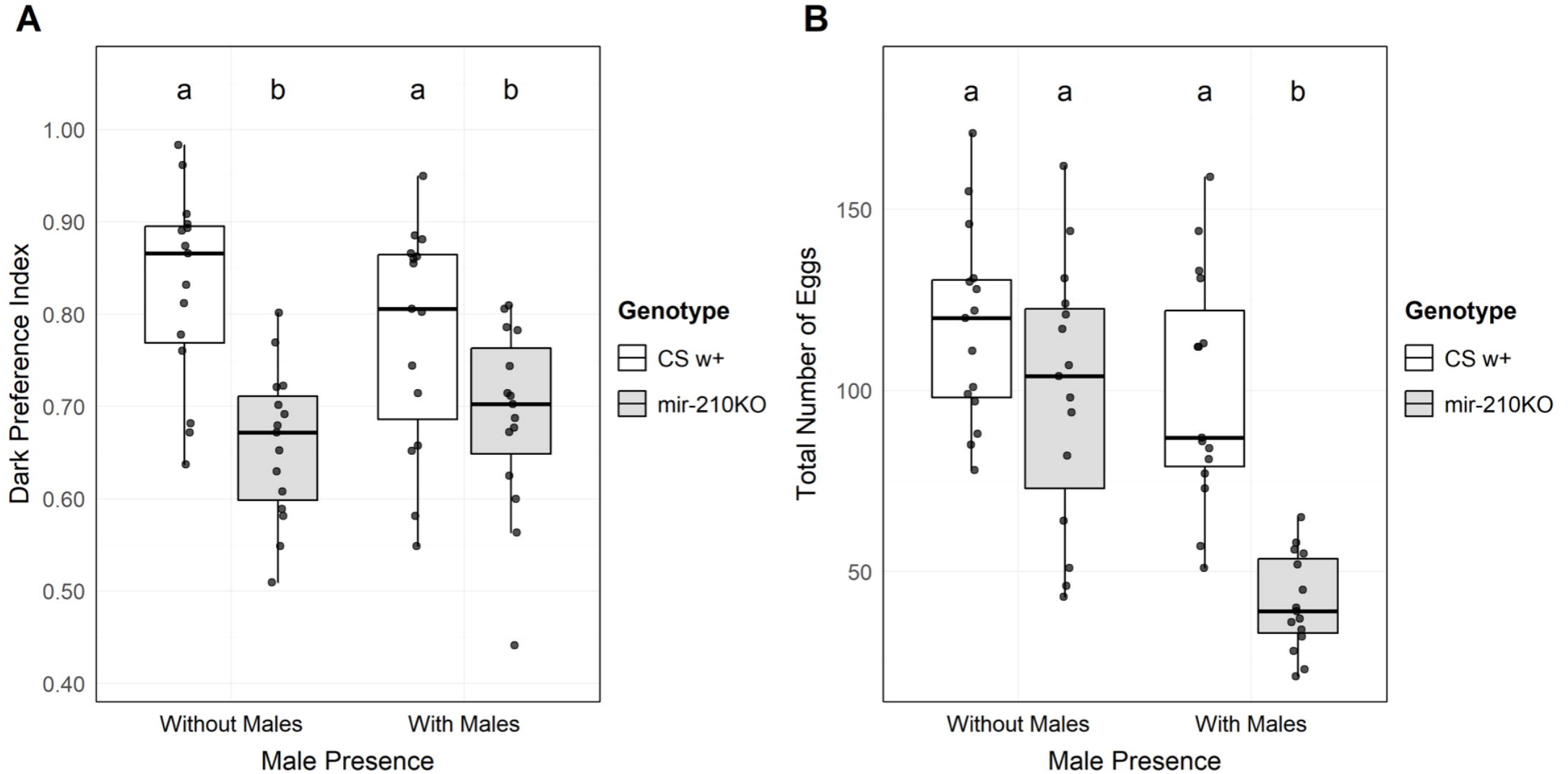
Loss of *mir-210* disrupts dark oviposition preference and male-modulated egg laying in mated *D. melanogaster* females. (A) Dark Preference Index, calculated as the proportion of total eggs laid on the shaded half of the arena (Dark / [Dark + Light]; bounded on [0, 1], with 0.50 representing no preference). *mir-210* knockout (*mir-210*KO) females show a significantly reduced dark preference compared to wildtype (CS w+) controls both without and with males (beta regression GLM, p = 6.60 × 10^−7^ without males; p = 0.0081 with males). (B) Total number of eggs laid over 24 hours (n = 15 arenas of 5 mated females per group). *mir-210*KO females exhibit a significant reduction in oviposition specifically in the presence of wildtype males (negative binomial GLM, genotype × male interaction p = 9.70 × 10^−6^; with-males contrast p = 3.21 × 10^−14^). Different letters above boxplots denote statistically significant differences among groups based on post-hoc pairwise comparisons of estimated marginal means (α = 0.05).

## 4 Discussion

Canalized behavioral states, including those associated with female reproductive status and task specialization, are fundamental to insect life histories. In this study, we demonstrate how miRNAs contribute to the canalization of behavioral state phenotypes in diverse insect clades by functioning as evolutionarily conserved regulators of neurogenetic networks. Through a combination of cross-species miRNA profiling, spatial expression analyses, and behavioral paradigms, we identified *mir-210* as a promising candidate regulator of sensory-driven behaviors in both honey bees and *Drosophila*. Our findings advance an emerging model in which miRNA function has been conserved across evolutionary time to stabilize behavioral phenotypes via neurosensory function.

Although global expression profiles in both *A. mellifera* and *B. terrestris* do not cleanly delineate along behavioral state, a small subset of miRNAs, including *mir-210*, are differentially expressed in both traditional and age-matched single cohort comparisons. Despite stability in the overall miRNAome across species and task, several miRNAs may contribute substantively to the canalization of behavioral states, a pattern consistent with established findings for *A. mellifera* in which miRNA regulation fluctuates across division of labor (Behura and Whitfield 2010; Greenberg et al. 2012). Task-associated differential expression of *mir-210* is particularly notable given its high degree of phylogenetic conservation. Patterns of *mir-210* expression are also consistent with a model in which *mir-210* assists the regulation of neural states underlying division of labor while supporting its role in the female reproductive states of *D. melanogaster*.

To address potential issues concerning sample size and statistical power in our *A. mellifera* RNA-seq analysis, we evaluated both pooled analyses across traditional and single-cohort colonies and stratified analyses of each colony type separately to ensure observed patterns were not artifacts of colony demography or pooling. Although separation based on age structure necessarily reduces statistical sensitivity, the persistent differential expression of *mir-210* across both pooled and separated *A. mellifera* analyses—as well as in our native *B. terrestris* re-analysis—supports the robustness of our findings. Future RNA-seq efforts incorporating larger numbers of biological replicates from both age-controlled and unadjusted colonies would allow finer resolution of task-associated miRNA changes and strengthen confidence in the generality of our observed patterns.

Additional analyses highlight conservation of the *mir-210* sequence across broad evolutionary time, with a notably high degree of conservation in the seed region. *In situ* expression data further validates *mir-210* enrichment in peripheral sensory structures and central processing centers of *D. melanogaster*, including the antennal and optic lobes. Due to the shared presence of *mir-210* in the sensory tissues of both insect models, we speculate *mir-210* arbitrates behavioral states by acting as a neuro-modulatory buffer in sensory integration networks. Although mechanistic explanations for such mediation remain hypothetical without *in vivo* validation of endogenous mRNA targets, the robust localization of *mir-210* to visual and olfactory systems implies it may fine-tune neuronal sensitivity to environmental inputs, potentially functioning alongside other stimulus-responsive miRNA networks responsible for maintaining neuronal homeostasis (McNeill and Van Vactor 2012; Hu and Li 2017; Park et al. 2021).

Functional validation in *Drosophila* further suggests *mir-210* plays a key role in modulating reproductive state-dependent behaviors. Loss of *mir-210* disrupts the wildtype oviposition behavior typically observed in mated females, indicating a failure to fully transition to a mated behavioral state. These *mir-210* associated disruptions closely mirror phenotypes observed when other post-transcriptional mechanisms fail to repress virgin-like behaviors in female flies (Garaulet et al. 2020; Garaulet et al. 2021). The emergence of atypical oviposition behavior, likely due to a breakdown in the canalization of post-mating behavioral response, remains consistent with the hypothesis that *mir-210* canalizes female reproductive state through its effects on sensory perception and integration. Additional research restricting *mir-210* loss to specific sensory tissues, in combination with temporal restriction during development, would help disentangle whether *mir-210*-dependent behavioral changes arise primarily from developmental processes or non-developmental sensory modulation.

More broadly, our findings suggest miRNA-mediated regulation represents a feasible evolutionary mechanism for the canalization of behavior. The distinct nature of miRNA regulatory networks, characterized by pleiotropic binding, buffering of target expression, and sensitivity to developmental timing, positions them uniquely in the context of behavioral transitions requiring both stability and flexibility. The repeated co-option of specific miRNAs, including *mir-210*, in both solitary and social insect lineages lends credence to our hypothesis that post-transcriptional regulators support new forms of behavioral specialization, emphasizing a fundamental aspect to how shared, derived molecular substrates and gene networks are repeatedly leveraged across solitary and eusocial contexts (Amdam et al. 2006; Kapheim 2016; Kocher and Kingwell 2024). In this model, the canalization of reproductive and task-associated behavioral states can be viewed as the emergent product of dynamic regulatory systems shaped by both developmental history and environmental input.

By integrating comparative genomics and behavioral assays, our study sought to identify a conserved role for miRNAs in stabilizing context-dependent behavioral states. Our data indicate *mir-210* is necessary for the proper execution and maintenance of mated female behavioral states in *D. melanogaster*, consistent with its presumed role in canalizing task-associated behavior in *A. mellifera*. While *mir-210* is unlikely to act as the sole post-transcriptional regulator of behavioral states in either model, its robust evolutionary conservation and dynamic expression in neurosensory tissues makes it a highly promising candidate for further study. In addition, deeper sequencing efforts in both species, including more granular anatomical resolution and increased statistical power, will inevitably yield additional miRNA candidates associated with behavioral states.

## Author Contributions

Yehuda Ben-Shahar, Eirik Søvik, Amy Kwan, and Preston W. Simpson conceived and designed the study. Jacob G. Holland, Eirik Søvik, Preston W. Simpson, and Nicole Leitner were responsible for data acquisition. Preston W. Simpson, Amy Kwan, and Lulu Lai analyzed the data. Preston W. Simpson, Amy Kwan, and Yehuda Ben-Shahar led the writing, and all authors revised and approved of the final manuscript.

## Acknowledgements

Small RNA library preparation was performed by the Genome Technology Access Center at the McDonnell Genome Institute (GTAC@MGI) at Washington University School of Medicine. We thank Hani Zaher and the rest of the Zaher Lab at Washington University in St. Louis for use of their CFX qPCR machine.

## Ethics Statement

The research in this study was undertaken using insect species not subject to formal institutional animal care and use committee (IACUC) approval. When required, all sampling and laboratory procedures were undertaken in accordance with relevant national and local regulations.

## Data Accessibility Statement

Raw sequencing reads and related metadata are available in the NCBI Sequence Read Archive under the BioProject Accession PRJNA1543062.

